# Viral metabolic reprogramming impacts global ocean biogeochemistry

**DOI:** 10.64898/2026.12.17.774911

**Authors:** Constanza M Andreani-Gerard, Antoine Régimbeau, Matthew B Sullivan, Damien Eveillard, Lionel Guidi

## Abstract

The Ocean plays a significant role in the global carbon cycle where marine microbes fuel a biological pump that modulates climate. Viruses infect a substantial fraction of them at any moment and are increasingly recognized as key carbon modulators, yet ocean models treat infection as a simple mortality term. This overlooks that infection turns host cells into virocells and their biogeochemical footprint. Here we propagate cellular-scale biology to the Earth-system scale by coupling genome-scale metabolic models of the cyanobacterium *Prochlorococcus MED4*, infected by the cyanophage P-HM2, with an ocean biogeochemical model. We show that viral metabolic reprogramming rewires 6.0±2.4 Gt C yr^-1^, 8.2±2.8 Gt C yr^-1^ and 0.7±0.4 Gt C yr^-1^ at 5 m, 55 m and 105 m depth of dissolved organic carbon (DOC), respectively. Moreover, virocells alter the quality of the chemical pool, broadening uptake toward semi-labile DOC and, in deeper waters, shifting release away from labile DOC toward more recalcitrant fractions. Infection therefore does not merely recycle carbon; it sets its lability and, hence, its fate—a feedback that reshapes the conditions selecting on host and virus alike. This mechanistic link between infection and carbon quality offers a route to resolving the uncertainty around viral contributions to global carbon budgets.

## Introduction

Marine photosynthetic microbes underpin global primary production, fixing carbon that fuels the biological carbon pump (BCP). The fate of this fixed carbon is modulated by a complex interplay of biological, chemical and physical processes [1]. Marine viruses are increasingly recognized as key players in this system. Viral lysis is estimated to divert up to ∼25% of photosynthetically fixed carbon into the dissolved organic carbon (DOC) pool [2], equivalent to 3.2 and 4.8 Gt C yr^-1^ from phytoplankton and bacteria, respectively [3]. Counting repeated cycling through the microbial loop, viral-modulated gross fluxes have been put as high as 145 Gt C yr^-1^ [4]. Gene abundance-based analyses further propose viral lineages as major predictors of carbon export to the deep ocean, with cyanophages among the most influential [5].

This influence stems from at least three mechanisms: lysis, viral metabolic reprogramming and phage resistance. When a virus kills its host, it lyses the cell and releases its contents directly into the DOC pool, altering both the magnitude and the quality of organic matter available [6]. Yet lysis is only the endpoint. During infection, viruses reprogram host metabolism, changing what cells take up and excrete well before they burst, so that the content ultimately released has already been reshaped by the infection process itself [7, 8]. Even uninfected survivors are affected. Resistance mutations, whether blocking viral entry or disrupting intracellular metabolism such as lipid production, slow growth and can make cells stickier [9]. Critically, none of these is carbon loss in a generic sense: the released materials span a spectrum of chemical lability, from compounds rapidly respired by the surrounding microbial community (*i.e.*, the viral shunt) to more resistant compounds that can aggregate and increase sinking rates (*i.e.*, the viral shuttle) [10]. Thus, viral infection is not just a source of carbon to the DOC pool, but a potential regulator of its fate [11, 12].

The biogeochemical impact of viruses is therefore contingent on the specific infection strategies, which vary along a continuum from lytic to lysogenic [13]. Across this continuum, phages alter host physiology through a range of mechanisms, including transcriptional interference, manipulation of host stress signaling or membrane permeability, auxiliary metabolic genes (AMGs), among others [14–18]. The latter are viral-encoded copies or variants of host metabolic genes that are transcribed by the host’s ribosomal machinery and can enhance, redirect or block specific host pathways [19, 20]. Regardless of the mechanism, active infection converges on a common outcome, the virocell, an infected cell whose metabolism differs systematically from that of an uninfected one [21, 22]. Multi-omics studies of marine phage–host systems have confirmed this: different phages infecting the same host can drive drastically different metabolic reprogramming, producing virocells with distinct chemical footprints [23]. This distinction matters for carbon cycling since virocells are not a marginal population. At any given moment, roughly one-third of living cells in the ocean are undergoing active infection [24].

Despite this molecular-level understanding, viruses remain largely absent from the models used to project ocean biogeochemistry, even though they operate across scales from molecules to ecosystems [25]. When included, viruses are typically represented through background loss terms that scale with host density, which capture mortality but treat infected cells as metabolically identical to uninfected ones, missing the virocell’s distinct contribution to the DOC pool [26, 27]. Most recent approaches distinguish between labile and recalcitrant lysis products [28] or dissolved and particulate organic pools alongside susceptible and infected host populations [29]. Nevertheless, even in such pioneering efforts, viruses are represented through externally prescribed, bulk physiological parameters that collapse the molecular complexity of infection into a handful of coarse, population-averaged descriptors (*e.g.*, burst size, latent periods, mortality rates). These parameters derive from a handful of cultured isolates, yet seawater typically contains ∼10^7^ viruses per mL [30], most without a cultivated representative or measured traits [31]. To bypass this gap, the metabolic consequences of infection can be derived from the genome-encoded changes in host metabolism. By representing the biochemical pathways engaged during infection, metabolic modeling can translate genome-encoded information into carbon flux predictions amenable to propagation through Earth system models [32]. Unlike fixed empirical parameterizations, these predictions can extend to hosts, viruses and conditions not yet directly measured, offering concrete hypotheses for model evaluation [33].

Here, we developed a modeling strategy to assess whether cellular-scale virocell alterations propagate to larger-scale models in ways that are significant enough to impact nutrient cycling. We chose *Prochlorococcus marinus* MED4 (hereafter MED4) as the host because of its ecological relevance in primary production across the global oceans [34] and the high quality of its available genome-scale metabolic model (GSM). Genomic, transcriptomic and targeted metabolic evidence shows that the cyanophage P-HM2 redirects MED4’s carbon metabolism and reducing power to fuel viral replication [35]. This redirection is mediated by the virus-encoded protein CP12, an inhibitor of the Calvin-Benson cycle, and the transaldolase *talC* that augments flux through the pentose phosphate pathway (PPP), supplying NADPH and sugar backbones for deoxynucleotide biosynthesis. Thus, building on this evidence, we designed the virocell around the AMG *talC* and the viral protein CP12. To capture its consequences, we then quantified the metabolic fluxes of endometabolites in virocells relative to uninfected cells, chemically characterized the resulting organic matter, and combined these two layers of information to predict how viral metabolic reprogramming reshapes the composition and lability of the global DOC pool. Together, these analyses provide the first estimate that connects the molecular details of viral infection to the fate of organic carbon in the ocean.

## Results

### Modeling virocell phenotypes on a cyanobacterial host

In this study, we go beyond viral particles by focusing on phenotypes before and after viral take over, this is, the uninfected host and the emerging virocells, respectively (Figure 1A). We used the GSM of an abundant marine cyanobacterium to assess how viral infection affects its metabolism. To model the virocell phenotypes induced by the cyanophage P-HM2, we added a chemical reaction accounting for the viral AMG *talC* connecting the Calvin-Benson cycle with the PPP (step 11 in Figure 1B). In addition, we constrained the chemical reactions encoded by the host’s genes *prkB* and *gap2* to represent the enzymatic interference induced by the viral protein CP12, which would result in partially blocked metabolic fluxes. Because we lack quantitative knowledge of how much carbon flux is blocked by CP12’s interference, we designed five virocell GSMs, spanning mild to strong infection severity by constraining 20%, 50%, 60%, 70% and 80% of optimal carbon fixation (steps 7 and 10 in Figure 1B).

**Fig. 1:**
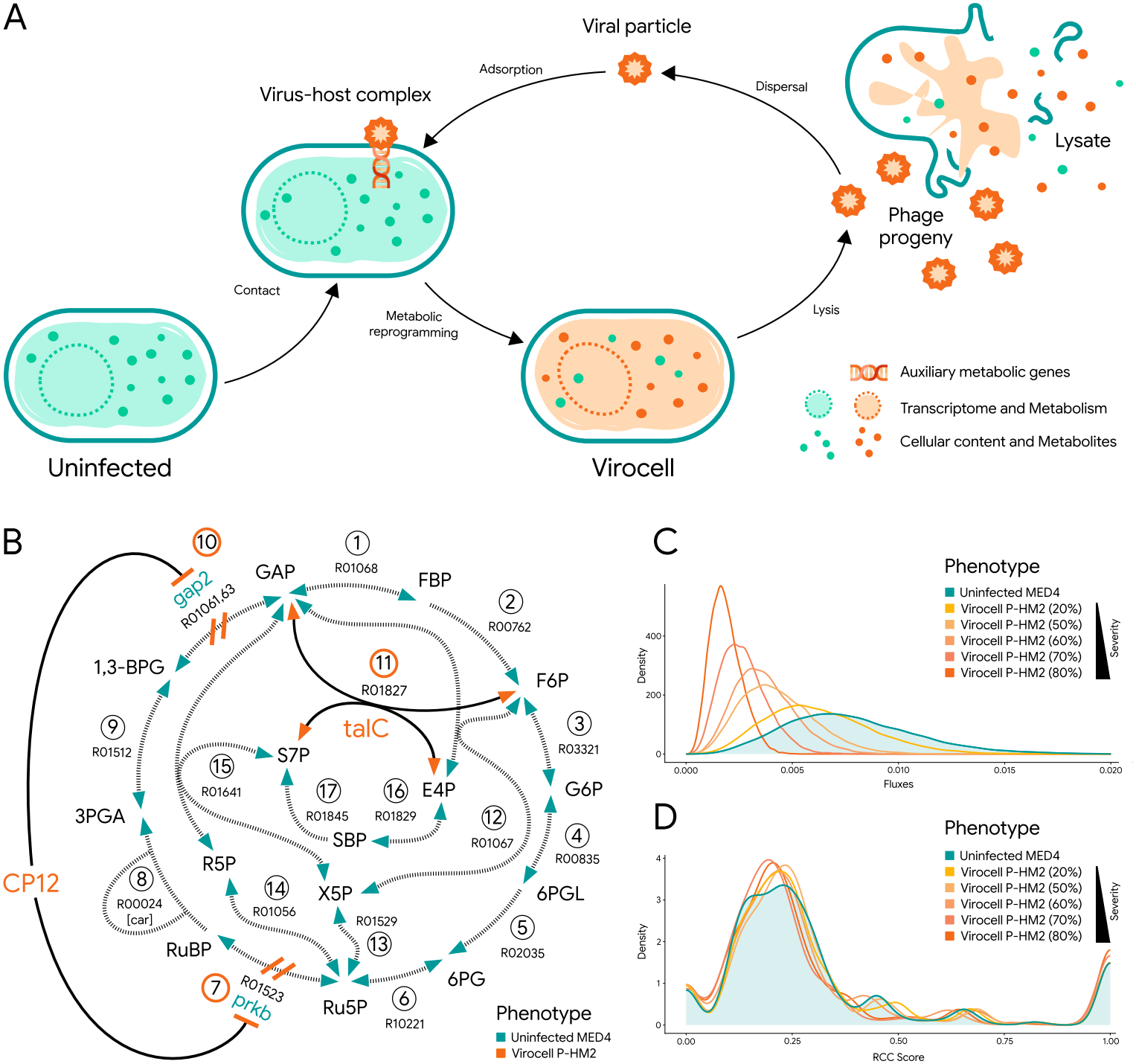
The virocell phenotype. (A) Description of the infection cycle with emphasis on the host before and after metabolic reprogramming, i.e, the uninfected MED4 and the active virocell, respectively. (B) Design of the virocell P-HM2. Steps 1 to 6 represent the PPP, steps 7 to 10 the Calvin-Benson cycle and steps 11 to 17 are shared. Step 8 performs carbon fixation and happens inside the carboxysome. Steps 7 and 10 are constrained to mimic the interference by the viral protein CP12. Step 11, a variant of the host’s *talB*, was added to mimic viral *talC*. Arrows show reversibility of chemical reactions. Reactions’ identifiers are those used in the original GSM iSO595 v7 and follow KEGG’s nomenclature. (C) 20,000 suboptimal fluxes of biomass in mmol gDW^-1^ h^-1^. (D) Ranked cumulative correlations (RCC), a score summarizing the ranked sums of absolute pairwise correlations from 20,000 flux samples of all reactions (n=992). GAP: glyceraldehyde 3-phosphate, FBP: fructose biphosphate, F6P: fructose 6-phosphate, G6P: glucose 6-phosphate, 6PGL: 6-phospho gluconolatone, 6PG: 6-phospho gluconate, R5P: ribose 5-phosphate, Ru5P: ribulose 5-phosphate, RuBP: ribulose biphosphate, 3PGA: 3-phospho glycerate, 1,3-BPG, S7P: septulose 7-phosphate, E4P: erytrose 4-phosphate, SBP: septulose biphosphate, X5P: xylulose 5-phosphate.

These targeted perturbations were sufficient to recover the cascading effects of viral-driven carbon redirection that experimentalists have reported, including redox rebalancing and nucleotide funneling (see Appendix A1). Briefly, the virus-encoded *talC* takes over the role of the host’s *talB*, shunting carbon away from the Calvin–Benson cycle through the non-oxidative PPP, thereby relieving the CP12 bottleneck. This carbon overflow is mostly funneled through the folate cycle to generate one-carbon units for the purine building blocks of viral DNA, while nucleotide metabolism is rewired toward deoxynucleotide synthesis. In parallel, the virocell boosts its reducing power and redox balance, upregulating electron transport chains and shifting cofactor preference. These coordinated events reflect the viral takeover of host metabolism repurposed for viral DNA replication and reproduce signatures measured by transcriptomics, enzymology and physiological assays [35].

The metabolic reprogramming described in Appendix A1 was inferred from fluxes that maximize growth rate, that is, from a single idealized state. In nature, however, cells are tightly constrained by nutrient availability: the oligotrophic ocean rarely allows organisms to reach their maximum feasible growth, so suboptimal scenarios are the norm rather than the exception [36]. Capturing them requires moving from the description of one optimal solution to the whole set of fluxes that the GSM can sustain (*i.e.*, that satisfy the linear thermodynamic constraints applied to the stoichiometric matrix under mass action law). We therefore inspected metabolic reprogramming by sampling the solution space of each GSM (see Methods). Using the chimeric biomass reaction as a proxy for growth rate, we observed a gradient in which increasing blockage severity progressively narrows the distributions and shifts the mode and mean biomass fluxes to lower values (Figure 1C). Furthermore, the virocell GSMs showed a metabolic connectivity distinctly decoupled from the uninfected baseline, indicating that the simulated infections broadly reconfigure metabolic behaviors as a whole (Figure 1D).

### The metabolic niche

Metabolic reprogramming may also change how the virocell exploits its environment, *i.e.*, how it depends on nutrient uptake. To address this, we used a formalism known as the *metabolic niche* [37], which projects the solution space of a GSM onto a subset of exchange reactions (see Methods). This allowed us to delineate all combinations of environmental phosphate (PO_4_) and ammonia (NH_4_) sustaining the growth of each phenotype (Figure 2A-B). Our results showed that the uninfected phenotype can grow across uptake fluxes of up to 5.22 and 1.57 mmol gDW^-1^ h^-1^ for NH_4_ and PO_4_, respectively (Figure 2A). Under the same theoretical environmental conditions, the metabolic niche of the virocell P-HM2 became progressively smaller as carbon flux blockage increased, while retaining the overall shape of the uninfected niche (Figure 2B). Maximum growth rate is achieved when NH_4_ and PO_4_ uptake fluxes are 0.855 and 0.036 mmol gDW^-1^ h^-1^, respectively, and dropped proportionally to the imposed constraint on the carbon flux (Figure S1). Because the metabolic niche can be ecologically interpreted as the fundamental niche, these results suggest that viral metabolic reprogramming shrinks the range of nutrient conditions that the host can inhabit and that the more severe the interference, the lower the biomass the virocell can putatively achieve. In line with this prediction, viral infection has been observed to substantially limit the biogeographical range of Prochlorococcus in the open ocean [38].

**Fig. 2:**
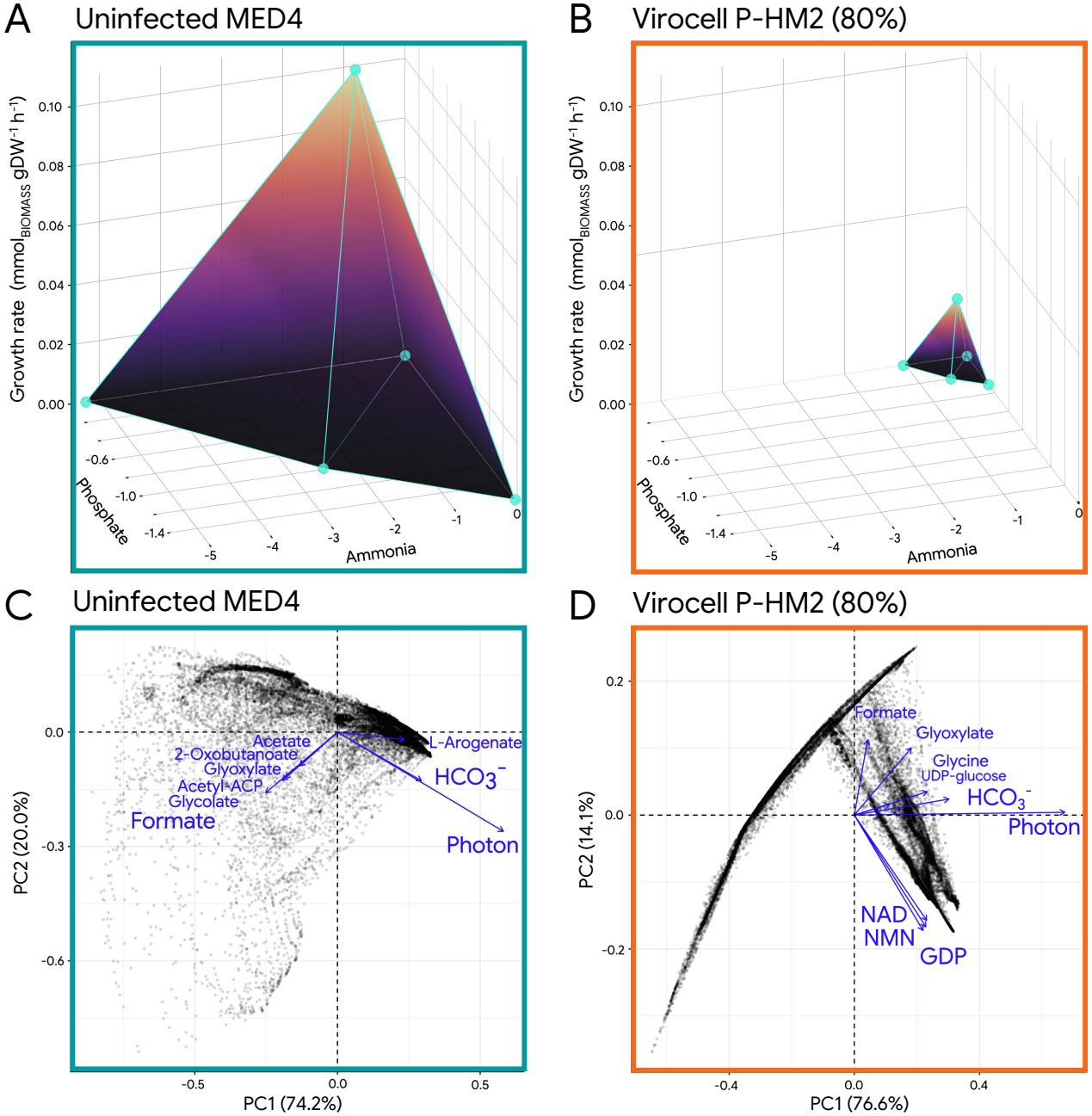
The metabolic niche. (A-B) The fundamental metabolic niche. Polytope volumes for ammonia and phosphate uptake with regard to biomass flux of (A) the uninfected host and (B) the virocell P-HM2 when 80% of carbon flux is constrained. Flux units are in mmol C gDW^-1^ h^-1^. Positive and negative fluxes depict production and consumption, respectively. (C-D) The realized metabolic niche. PCA biplots for unscaled metabolic fluxes (n=539) at the surface layer (5 m depth) between 40*^◦^*S and 40*^◦^*N, *i.e.*, 28,800 flux samples per GSM, obtained from the genome-to-earth approach for (C) the uninfected host and (D) the virocell P-HM2 when 80% of carbon flux is constrained. Identical flux vectors were dereplicated. Among those labeled, consider them as unique unless otherwise declared as follows. (C) *Glycolate*: Malonyl ACP. *Acetate*: S-Malate, Fumarate, Succinate, Oxaloacetate, D-Glycerate, D-Glyceraldehyde, Glycerol, Glycerone, Hydroxypyruvate, Hydrogenobyrinate, Precorrin 8X. (D) *NAD*: NADH, NADP, NADPH. *GDP*: GMP, GTP, Guanosine-3,5-bisdiphoshate (ppGpp), Guanosine-3-diphosphate-5-triphosphate (pppGpp). *Glycine*: Iminoglycine. *UDP-glucose*: UDP-alpha-D-galactose, UDP-glucuronate, UDP-D-galacturonate.

### Viral-driven reorganization of intracellular metabolism

The metabolic niche describes what a phenotype could do in theory, not what it actually does. Nor does it tell us where these conditions occur or how often they sustain the metabolic behavior. We therefore asked how each phenotype would behave under more realistic environmental conditions. To address this, we simulated each phenotype across the global ocean by feeding the GSMs with the nutrient and light conditions provided by an ocean biogeochemical model [39], following a recent genome-to-earth framework [32] (see Methods). This yields an ecological abstraction of the realized niche, *i.e.*, a subset of the fundamental niche that a marine organism can actually occupy in natural settings (see Appendix A2). Since experimental studies have consistently shown that intracellular and extracellular metabolite profiles differ markedly between uninfected cells and their virocell counterparts [40], we designed a per-metabolite ‘leak’ strategy to probe internal metabolic fluxes within the GSMs (see Methods). This revealed phenotype-specific metabolic profiles.

To understand how these compositional shifts arise, we first examined the uninfected baseline and found that it was strongly driven by light and HCO_3_^−^ availability reflecting the relevance of the energetic and carbon inputs (Figure 2C). We also observed a positive association of such inputs with L-arogenate, a precursor of aromatic amino acids, and a negative one with formate, glycolate and other byproducts of photorespiration. Namely, under high light and inorganic carbon availability, carbon fixation runs efficiently in the uninfected host and generates a surplus of biosynthetic intermediates that feed into the shikimate pathway. Conversely, photorespiratory byproducts accumulate when energetic input outpaces carbon supply, forcing the host to dissipate reducing power through detoxification rather than growth. Our findings suggest that L-arogenate might serve not only as a physiological marker for aromatic amino acid production but also for an active, healthy photosynthetic metabolism.

As infection severity increased, the metabolic architectures of the virocell progressively diverged, reorganizing the host’s metabolic priorities (Figure S3). At the extreme, with a more stretched ordination, a suite of nucleotide derivatives central to redox balance (NMN, NAD, NADH, NADP, NADPH), energy transfer (GMP, GDP, GTP) and stress signaling ((p)ppGpp) emerged as correlative axes opposed to formate and glyoxylate (Figure 2D). The metabolic spread between these two extremes reflects the plasticity required to continuously navigate trade-offs in resource allocation [41, 42]. Nucleotide turnover channels energy production and redox homeostasis toward a coordinated regulation of oxidative anabolism, enabling the cell to grow out of the photorespiratory bottleneck [43]. This is consistent with the activation of reactions involved in folate-mediated one-carbon metabolism, which are known to supply thymidylate biosynthesis [44], alongside the concurrent activation of pyrimidine metabolism itself (see Appendix A1). Rather than simply suppressing host metabolism, infection systematically reorients it toward nucleotide-driven redox and energy pathways, as the counterbalance to photorespiratory dissipation.

### Ocean-wide projections of metabolic reprogramming

Our ‘leak’ strategy can deliver the fluxes of 539 metabolites with monthly resolution and down to hundreds of meters depth. However, here we will focus on a single case study (Figure 3) to highlight the significance of the approach for biogeochemical studies of the ocean. We selected free fatty acids (FFAs), a conglomerate resulting from hexadecanoic acid, octadecanoic acid and tetradecanoic acid, to leverage spatial and temporal projections of their production across the global ocean. Comparison of fluxes showed that viral metabolic reprogramming has environmental dependencies in all virocells designed, with a high sensitivity to carbon constraints (Figures S4).

**Fig. 3:**
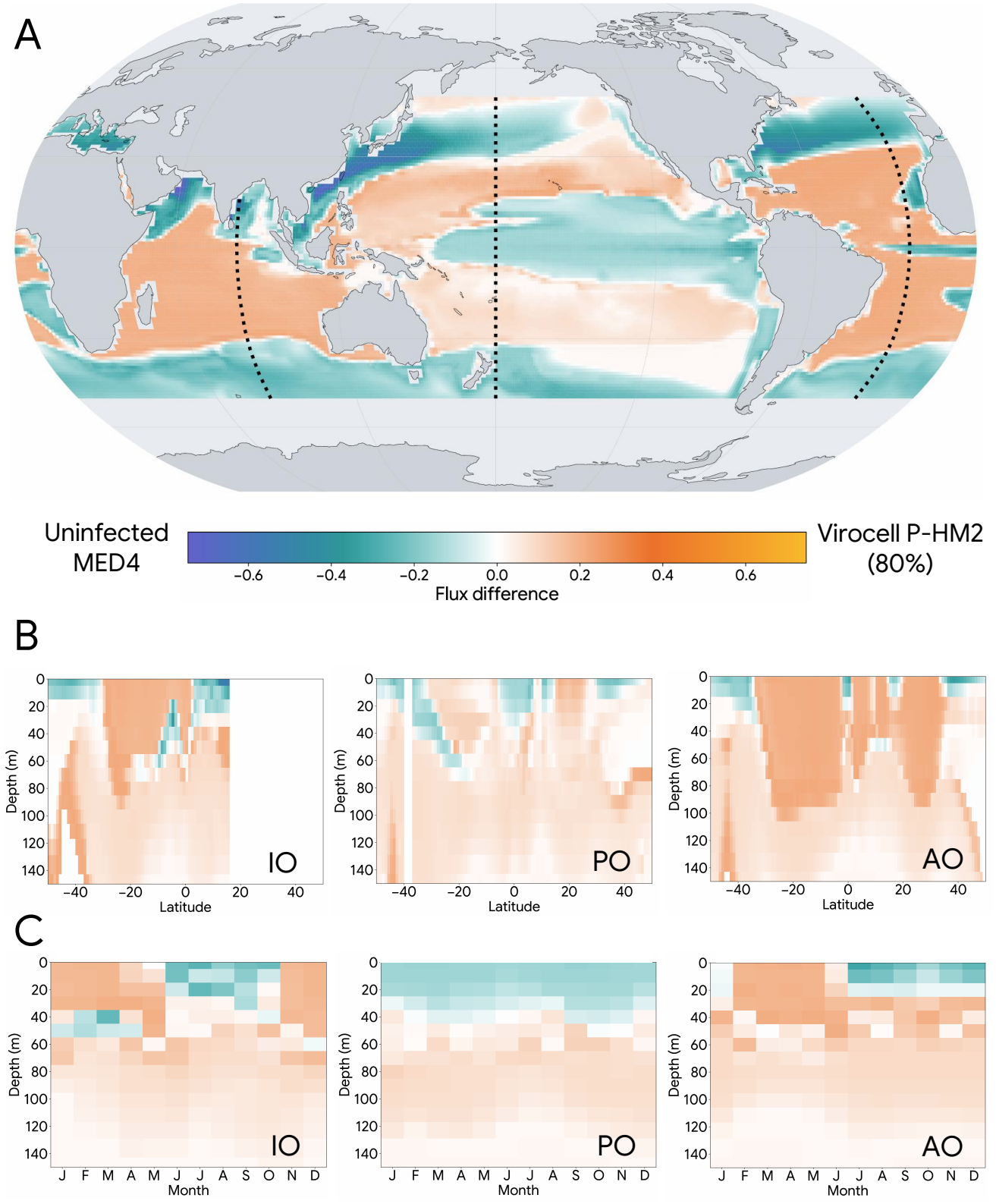
Global projection for compared fluxes of free fatty acids. (A) Spatial variability of the absolute difference of normalized, pseudolog-transformed fluxes for the uninfected host versus the virocell P-HM2 80%. Maps are projected for the first depth layer, *i.e.*, 5 m from the ocean surface in December. Dotted lines are transects in the Indian Ocean (IO), Pacific Ocean (PO) and Atlantic Ocean (AO). (B) Vertical resolution down to 150 m for IO, PO and AO transects. (C) Seasonal variability at equatorial latitude for those same transects. Positive and negative values indicate where the virocell and the uninfected host exhibit greater production fluxes, respectively.

For example, at the surface in December, the spatial pattern resulting from the comparison of the severest virocell against the uninfected phenotype is mixed (Figure 3A). The uninfected host generally produces more FFAs in coastal waters and along the Pacific equatorial belt, while the virocell exhibits higher production in the open oligotrophic ocean, notably the subtropical gyres of the Indian and Atlantic oceans. The most extreme difference in favor of the host occurs in the Arabian Sea (19.5°N, 58.5°E), where the uninfected phenotype produces 0.091 compared to 0.014 mmol C gDW^-1^ h^-1^ in the virocell, i.e, about a 6.5-fold difference. Conversely, the strongest virocell-driven production is marginal and occurs in the subtropical Atlantic (27.5°N, 58.5°W), where the virocell produces 0.0134 against 0.0126 mmol C gDW^-1^ h^-1^ in the host.

Vertically, the host’s advantage was confined to the upper layers, whereas in deeper waters FFAs production prevailed in the virocell P-HM2 in the three studied transects (Figure 3B). This implies that the viral reprogramming of FFAs becomes more pronounced under the low-light of the deep chlorophyll maximum and below, where the host’s photosynthetic capacity is limited and the virocell’s alternative carbon routes may confer an advantage. We hypothesize that the virocell dissipates excess carbon and reducing power *via* FFAs, potentially stockpiling these molecules for its own metabolic needs [45]. In addition, FFAs production also varied seasonally (Figure 3C). For instance, in the equatorial Indian Ocean, the uninfected phenotype dominates FFAs production from June to October in the upper ∼20 m and again from January to April at ∼50 m depth. In the Atlantic Ocean, it dominates from July to January in the same shallow layers. In the Pacific Ocean, the pattern is steady throughout the year at this latitude. Along the 40°S parallel, the uninfected host consistently produces more FFAs than the virocell at the surface across all ocean basins, all year round (Figure S5), which may reflect the surplus of biosynthetic intermediates generated by efficient carbon fixation in the high-nutrient waters of the Southern Ocean [46]. These complex spatial and temporal patterns suggest that the biogeochemical consequences of viral infection are not uniform across the ocean, but depend on where, when and how severely host metabolism is reprogrammed.

### Biogeochemical impacts of viral-driven DOC

Beyond FFAs, the virocell P-HM2 produces and consumes hundreds of other metabolites differently from the uninfected host. By converting metabolic fluxes from our ocean-wide projections into Gt C yr^-1^ (see Methods), our modeling strategy revealed that altogether metabolic reprograming by the cyanophage P-HM2 rewires 6.0±2.4 Gt C yr^-1^ at 5 m, 8.2±2.8 Gt C yr^-1^ at 55 m and 0.7±0.4 Gt C yr^-1^ at 105 m. Whether this altered DOC contributes to carbon sequestration depends on its lability, *i.e.*, on how long it can resist microbial consumption. If it persists long enough to be exported below the sunlit layers by mixing and sinking particles, viral reprogramming could influence carbon export and remineralization far beyond the host’s natural habitat [47]. To assess this, we classified more than 500 metabolites into *labile*, *semi-labile* or *semi-refractory* DOC fractions, based on their chemical features (see Methods), and found that viral reprogramming alters the partition of consumed and produced DOC (Figure 4).

**Fig. 4:**
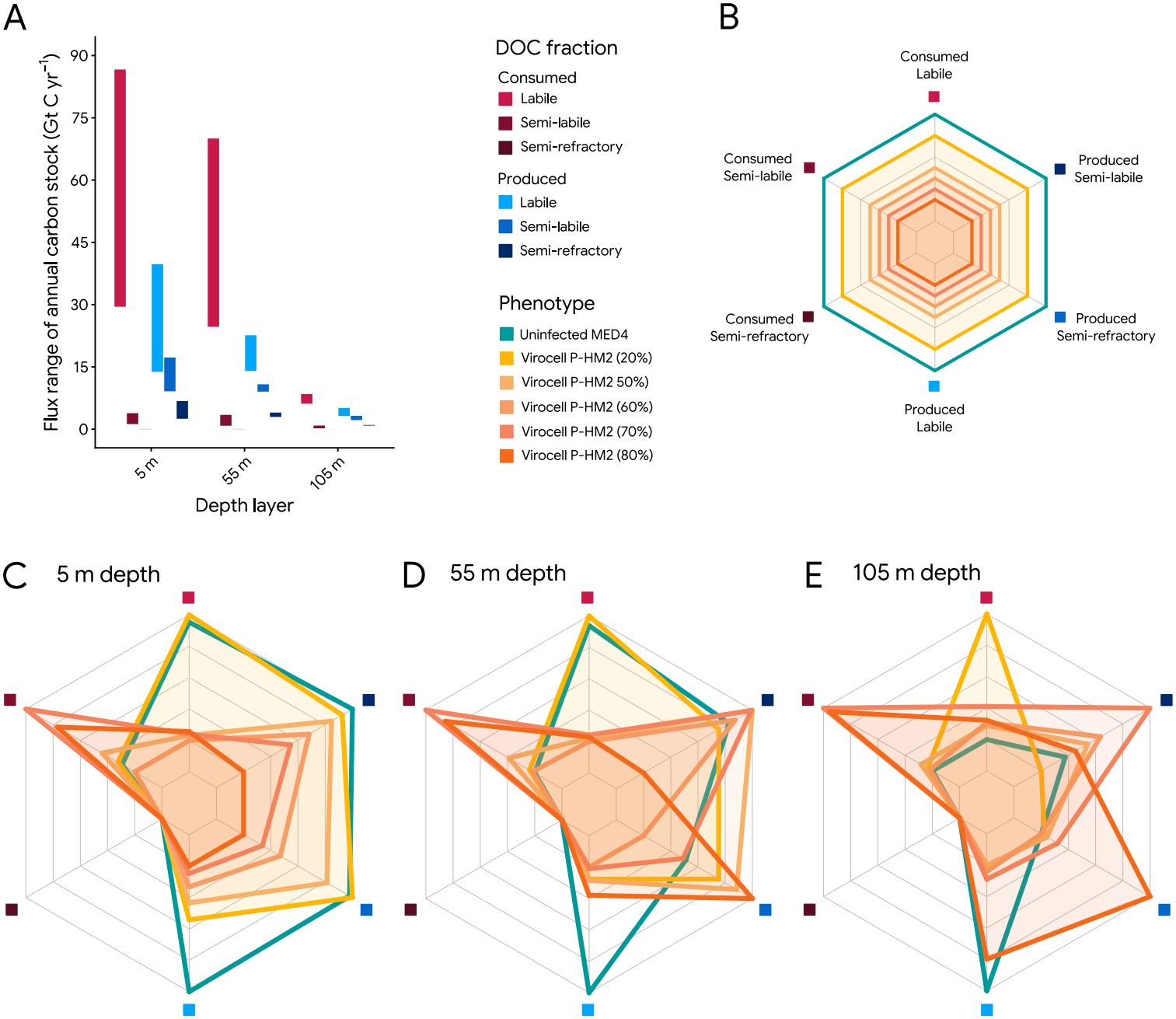
Changes in lability of consumed and produced DOC. (A) Quantitative description of min and max ranges of DOC fractions by depth layer. (B) Expected summed raw fluxes if linear response to carbon constraints. (C-E) Qualitative description of DOC fractions by depth layer. Each axis is scaled to its own min and max range.

Both consumption and production of all DOC fractions decreased with depth (Figure S6), reflecting reduced metabolic activity under light limitation. Consumption was strongly skewed toward labile compounds: the uninfected host consumed 98%±1% labile and 2%±1% semi-labile DOC, while the virocells consumed 93%±4% and 7%±4%, respectively. No phenotype consumed semi-refractory DOC at any depth (Figure 4A). Production, in contrast, included a larger contribution from more recalcitrant DOC. Namely, the uninfected host produced 59%±0% labile, 28%±0% semi-labile, and 13%±0% semi-refractory DOC, whereas the virocells produced 48%±1%, 36%±1%, and 16%±1%, respectively. This corresponds to a viral-driven decrease in labile DOC of 5% for consumption and 11% for production along the water column. The semi-labile fraction increased by 5% for consumption and 8% for production, while semi-refractory DOC increased by 3% for production, with no change for consumption.

Furthermore, we observed virocell-specific alterations that did not follow the expected linear trend coming from the designed carbon constraints (Figure 4B). Namely, virocells consumed more semi-labile DOC than the host along the water column (Figures 4C-E), a pattern that intensified with depth and was particularly strong for the two more severe virocells (Δ+127±35%, Δ+287±40% and Δ+310±13% at 5 m, 55 m and 105 m, respectively). Whereas consumption of labile DOC only surpassed the healthy baseline at 105 m (Δ+6%±2%), besides the mildest virocell (Δ+4%, Δ+5% and Δ+38% at 5 m, 55 m and 105 m, respectively). Conversely, virocell-driven production of labile DOC was always lower than that of the uninfected host (Δ-39±13%). Production of more recalcitrant DOC, by contrast, increased with depth for some but not all virocells (Figure 4D). At 105 m, semi-labile production increase varied widely among virocells (11±18%) and all but one increased the semi-refractory production (Δ+6±4%, Figure 4E).

Together, these results suggest that viral metabolic reprogramming reshapes not only how much DOC the host handles but also its quality. By producing less labile and more semi-labile and semi-refractory compounds, virocells divert carbon from the fast microbial loop toward fractions that resist consumption for longer, which could extend its residence time and favor sequestration. Their greater uptake of semi-labile DOC, and of labile DOC at depth where supply is limited, may in turn accelerate turnover of these pools and partly offset that persistence. Because production and consumption are reprogrammed in different directions and to different extents, the net effect on the DOC reservoir is unlikely to be a simple transfer between fractions. Resolving virocells may therefore help disentangle this complexity and reveal them as potential, largely overlooked modulators of the ocean’s carbon cycle.

## Discussion

This study reveals how viral reprogramming rewires central carbon metabolism and its cascading effects. Given our interest in assessing whether cellular-scale virocell biology mattered at larger scales, we leveraged prior virocell infection experiments to couple metabolic modeling with environmental inputs from a state-of-the-art ocean model. We predict not only how infection alters host physiology but also how these alterations would manifest as chemically distinct substrate consumption and production that underpin microbial interactions and global biogeochemical nutrient cycling.

At the local scale, intracellular metabolite concentrations are typically orders of magnitude higher than those in the surrounding seawater [48], so each lysis event releases a concentrated pulse of organic matter into an otherwise fairly dilute environment. This pulse is not a rare event but a constant, ocean-wide process [24]. Previous work showed that morphologically distinct phages infecting MED4 release DOC with different optical properties and bioavailability [49]. Here, we show that even the same phage can release chemically different DOC depending on infection severity. In general, we found that infection by the cyanophage P-HM2 broadens substrate use toward semi-labile DOC and, as light limitation unfolds, shifts production away from labile DOC toward more recalcitrant fractions. The acclimation strategies that virocells deploy make single viral coefficients a shallow description of such a complex system that varies with stratification and season [50, 51], leaving the onerous task of parameterizing the ODEs that govern viral dynamics largely unrewarded. This reinforces the case for models to resolve infection dynamics mechanistically and at the molecular level. To this end, some metabolite signatures could serve as biochemical markers of infection activity [52, 53], offering models a tractable way to constrain and validate how infection tips carbon toward the shunt or the shuttle.

The existence of these signatures has a corollary: viral-driven carbon is not chemically neutral. If viral infection systematically alters the balance of the longer-lived DOC fractions, then viruses—beyond simply killing cells—modulate how much carbon is retained near the surface, made available for export, or held in transit long enough to influence microbial community composition and nutrient regeneration [54, 55]. In this sense, viral lysis does not simply remove biomass from the system; it actively shapes ocean functioning and the movement of carbon and nutrients through it [56]. In bloom-forming systems, viral infection creates a metabolically accessible niche that selectively enriches heterotrophic taxa capable of exploiting virus-induced changes in host metabolism and some of these bacteria synergistically accelerate host mortality, further amplifying the balance between the shunt and the shuttle [57]. In a Lamarckian sense, the virocell is a case of phenotypic plasticity instructed by the virus, whose metabolic consequences may constitute a niche construction that feeds back on the selective pressures acting on host and virus alike [58, 59].

The phenotype-specific patterns captured here, spanning a single host, represent a certainly modest fraction of the diversity present in natural viral communities, where host range and infection strategy vary far beyond what any five virocell GSMs and three input nutrients can simulate [60]. Extending this framework across broader viral and host diversity is therefore a critical next step, one that could clarify whether the patterns of lability and recalcitrance observed here generalize into a systematic, ecosystem-scale mechanism shaping carbon partitioning and loss across the global ocean [61]. As genome-resolved data on viral diversity continue to expand, future efforts should develop experimentally validated GSMs of additional hosts. Equally important to primary producers is including heterotrophic microbes that consume the released DOC [62]—and are themselves susceptible to viral infection—enabling a more realistic representation of the complexity of marine microbial communities.

Encouragingly, recent GSMs from hundreds of marine metagenomes showed that virus-encoded AMGs preferentially target reactions that are central to the stability of community-wide metabolic phenotypes [63]. This suggests that viruses are not peripheral players but integral to the metabolic architecture of marine microbial communities, providing a blueprint that aligns with our virocell-centered framework and points toward its scalability. More broadly, our findings, together with emerging community-scale metabolic insights, underscore the need to shift how viral dynamics are represented in ocean models toward molecularly explicit, genome-informed processes that incorporate virocell-derived carbon as a mechanistically grounded variable. Ultimately, resolving the virocell’s metabolic footprint is not just a matter of refining model parameters, but of recognizing that viruses actively engineer the ocean’s carbon cycle from the inside out, with consequences that ripple from the single cell to the global climate, ultimately tuning the strength of the BCP.

## Methods

### Defining the uninfected phenotype

We handled the manually curated GSM of *Prochlorococcus marinus* strain MED4 (iSO595 v7) with Cobrapy v0.29.1 [64]. We chose this GSM as it has been shown to reproduce experimental growth rates and exchange fluxes [65] and was later substantially enhanced to represent the complete Entner–Doudoroff pathway, enable dynamic carbon storage and expand transport capabilities [66]. We introduced a few modifications to address duplicated reactions involved in carbon metabolism. Namely, we replaced D-glucose 6-phosphate and D-fructose 1,6-bisphosphate in reactions R04780 and R02736, respectively, with their beta anomers as R00762 and R00835 already display the corresponding default alpha configurations. For consistency, alpha-D-glucose 6-phosphate was renamed as D-glucose 6-phosphate in R02739 and R02740, while R00959 was deleted as the default configuration is already in R08639. Lastly, reaction R01070 was deleted because D-fructose 1,6-bisphosphate is a symmetric molecule and, thus, the beta configuration does not exist, while the default one is already in R01068. Note that identifiers belong to the KEGG nomenclature [67]. Reversibility and protonation of reactions were corroborated using ModelSEED [68]. Of the 992 reactions, 108 represent transports across membranes from or to the cytosol and 101 represent exchanges with the environment, meaning that 783 perform metabolic transformations. For the full list of reactions, refer to Table S2. We defined this minimally modified GSM as the *uninfected phenotype* and then introduced further modifications to design virocell GSMs simulating viral metabolic reprogramming.

### Designing the virocell P-HM2

The *virocell P-HM2* GSMs simulate an intercepting step between the Calvin-Benson cycle and the PPP, found in both cyanobacterial hosts and cyanophages [35]. Consequently, the chemical reaction that transforms glyceraldehyde 3-phosphate and septulose 7-phosphate into erytrose 4-phosphate and fructose 6-phosphate (F6P) was already present in MED4 (R08575). We added an alternative involving the beta anomer of fructose-6-phosphate (R01827) and its conversion to glucose-6-phosphate (R00771) to track the metabolic changes due to viral reprogramming, with an altered carbon currency. Because removing those reactions would collapse the system, highlighting their critical role for growth and survival, we constrained the upper boundaries of R01061, R01063 and R01523 to 3.76, 2.35, 1.88, 1.41 and 0.94 mmol C gDW^-1^ h^-1^ to simulate a 20%, 50%, 60%, 70% and 80% blockage of carbon flux due to CP12. GSMs in SBML format and the script `mk_virocells.py` generating them are available in https://github.com/cmandreani/Viral_Oceans. We validated changes in suboptimal scenarios by sampling 20,000 fluxes of each reaction using the OptGpSampler [69], wrapped in Cobrapy, with a thinning of 2000 and the seed 117 to ensure reproducibility. Pearson’s pairwise correlations of all reactions were calculated with the built-in function `cor` in Python v3.12.8. Density plots were obtained with ggplot2 v4.0.3 [70] in R v4.4.1 [71].

### Computing the metabolic niche

Following the mathematical framework proposed by Régimbeau et al (2022) [37], the solution space of each GSM is projected onto a smaller one composed of a subset of reactions of interest. It embeds a property called the *survival condition* that guarantees that the organism’s growth rate is at least as fast as its death rate. The subset of solutions describes the metabolic niche N defined by:

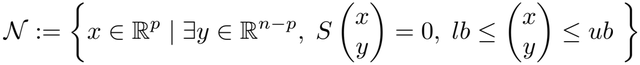

The resulting theoretical space serves as an ecological abstraction of the fundamental niche when only considering the organism’s genomic background. Given that all constraints are linear, the convex polytope of reduced complexity can be described enumerating of its vertices (*i.e.*, the V-representation). The metabolic niche of each GSM was computed with the script deposited at https://gitlab.univ-nantes.fr/aregimbeau/metabolic-niche, setting no minimum or maximum biomass, using the exchange reactions ‘AmmoniaEX’, ‘FAKEOrthophosphateEX’, ‘R00024’ and ‘BiomassEX’. Polytope plots in 3D were generated with the script `plot_polytope.py` deposited at https://github.com/cmandreani/Viral_Oceans. The V-representation was then converted into the intersection of the corresponding half-spaces (*i.e.*, the H-representation) to compute the hypervolumes via multi-objective linear programming with lrs from the lrslib library v7.1 [72].

### Realized metabolic niche across the global ocean

The modeled phenotypes were propagated across the ocean using the protocol developed by Régimbeau et al (2025) [32]. Essentially, by introducing an abstract environmental pool that acts as an extracellular compartment, an Earth system model (ESM) can provide the maximum range for nutrient uptake in a GSM. This allows environmental nutrient availability to be set without forcing the GSMs toward a fixed initial condition. Exchange reactions defining the metabolic niche were modified to interact with the environmental pool. The environmental pool was fed using monthly values from a regular year obtained from Nemo-PISCES [39]. Note that Nemo-PISCES describes most studied ocean nutrients, i.e, phosphorus (PO_4_), nitrogen in the forms of ammonia (NH_4_) and nitrate (NO_3_), silicon (Si) and iron (Fe) using light as the sole energy source. In this study, only light, PO_4_ and NH_4_ were considered, as MED4 does not uptake NO_3_ or Si, while the inclusion of Fe returned infeasible solutions due to coplanarity of half-spaces. We modified the chemical reaction responsible for the step fixing inorganic carbon into 3-phospho-D-glycerate inside the carboxysome (R00024) to interact with the light fed to the environmental pool. The script `minimo.py`, the nc file with monthly values and the name equivalence of exchange reactions between GSM and ESM are deposited at https://doi.org/10.5281/zenodo.15047395. The `carbon` argument parameterizes the system’s carbon composition, which, in a steady-state GSM, corresponds to the carbon stoichiometry in the chimeric biomass reaction; here it was thus set to 37 mmol (104.0 ATP + 104.0 H2O + 0.649 protein + 0.128 lipid + 0.056 cell wall + 0.053 ribonucleic acids + 0.043 pigments + 0.032 bio pool + 0.027 mineral + 0.023 amino acid pool + 0.013 deoxyribonucleic acids + 0.001 free nucleic acids →104.0 ADP + 104.0 Pi + BIOMASS). The output of this tool is a global projection of growth rate at one-degree resolution across latitude and longitude, with 31 layers spanning ocean depths from surface down to ∼4000m. Those 24,105,600 data points, that result from connecting the ESM to the GSM, define the limits of the organism’s growth. Within our modeling framework, they compile an ecological abstraction of the realized niche on Earth for the studied organism.

### Measurement of the system’s inner metabolic state

To go beyond growth and better understand the viral rewiring of the host’s metabolism, we developed a strategy that probes the metabolic network, one metabolite at a time, overcoming the black box paradigm by rendering its internal workings directly observable. Briefly, we defined every metabolite in each GSM as of interest and forced it to leak, individually, from the cytosol to the extracellular compartment. Of the 686 metabolites involved in the 783 metabolic reactions, 59 were dismissed, mostly because they did not contain C atoms (Table S3). From the 627 selected for analysis, 65 already had reversible transport and exchange reactions. For the remaining, we added them individually to each phenotype’s GSM, simulating artificial “piping” and “leaking” processes. The script `pipe_and_leak.py` for automatically generating these 562 modified GSMs per phenotype is available at https://github.com/cmandreani/Viral_Oceans. All exchange reactions were then used to recompute the metabolic niche and, in addition to growth, project the auxiliary fluxes for each individual metabolite. Note that while the observation itself disturbs the system, all observations are equally biased by a single leaking point, making the outputs comparable across GSMs when the same metabolite is analyzed. The output of this tool is raw fluxes in units of mmol C gDW^-1^ h^-1^. The pipeline ran without errors for 539 metabolites (86%) that were considered in downstream analyses.

### Describing and comparing phenotypes

For description of phenotypes, PCAs of metabolic fluxes extracted from the depth layers 0, 5 and 10 (*i.e.*, 5m, 55m and 105m) in December were performed with the `stats::prcomp` function and plotted with `fviz_pca_biplot` from the factoextra package v2.0.0 [73] in R v4.4.1. No scaling was performed as all data have the same flux units. Data were pseudolog-transformed with 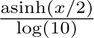 to handle near-zero and negative values. We dropped all flux values above 40°N and below 40°S as ESMs do not yet provide reliable projections for Prochlorococcus at those latitudes.

For comparisons across phenotypes, raw flux values for each metabolite were first normalized by the corresponding biomass flux and then pseudolog-transformed as described above. Comparisons depict the absolute magnitude of the difference while tracking the phenotype with the higher absolute flux using: |*V* − *U* | · sign(|*V* | − |*U* |). Global projections of metabolite fluxes extracted from surface layers (*i.e.*, 5m depth) in June and December were plotted with cartopy v0.25.0 [74] in Python v3.12.8. Polar regions were excluded to avoid misleading the reader regarding the presence of cyanobacteria, which are expected to exist in very low abundance [75]. Vertical projections along transects in the Pacific (179.5*^◦^*E), Indian (83*^◦^*E) and Atlantic (25.5*^◦^*W) oceans were extracted in December from the surface down to ∼200m. Similarly, seasonal variations of vertical projections were assessed monthly for those same transects at the equatorial latitude. A Jupyter notebook exemplifying how to explore metabolites at any depth layer and any month is deposited at https://github.com/cmandreani/Viral_Oceans together with all required flux files.

### Assigning chemical properties to metabolites

Metabolites were classified through extensive manual curation as *labile*, *semi-labile*, or *semi-refractory* after in-depth assessment of molecular weight, atomic numbers of C, N, P and S, aromatic rings, aliphatic rings, spatial scores, topological polar surface area (TPSA), and the Wildman-Crippen LogP index describing hydrophobicity. We used the online PubChem collection to match metabolite names with relevant synonyms and CID identifiers. We automatically extracted SMILES chemical structures using pubchempy v1.0.5 [76]. Chemical structures were used as input to RDKit v2026.03.1 [77] in Python 3.12.8 to extract chemical features. Following the operational fractions defined by Hansell (2013) [47], we selected only recalcitrant DOC that applies to modern carbon—such as that released from cellular content after viral lysis. Briefly, we started from the assumption that all metabolites were labile, meaning that their presence in the ocean is fleeting (hours to a few days), unless chemical features pointing to a longer lifetime were found.

Specifically, we classified molecules bearing long hydrocarbon chains, aromatic cycles, or macrocyclic rings as *semi-labile*. This fraction is expected to have lifetimes of months to years and comprises 70 metabolites (13%), including aminobenzoates, isoprenoids, tetrapyrroles, heterocyclic cofactors, fatty acids and complex lipids. In addition, molecules with high hydrophobicity (logP*>*10) or no N, O, P or S atoms that could serve as entry points for enzyme cleavage were classified as *semi-refractory*. This fraction is expected to have lifetimes up to 20 years and comprises 19 metabolites (4%), including pigments like acyclic, monocyclic and bicyclic carotenes. Hence, 450 metabolites (83%) compose the labile fraction. Details on chemical properties are provided in Table S4. Note that turnover rates in the ocean are highly variable, depending on multiple factors such as microbial community structure, associated hydrolytic enzymes, light attenuation and nutrient availability [78]. Since these factors vary with depth, recalcitrant fractions are not static along the water column. We therefore restricted our lability assessment to the upper 100 m depth and accepted the uncertainty coming from our fixed, structure-based classification which cannot capture how the lability of a given compound changes with local conditions. Our fractions should thus be read as relative indicators of persistence, suitable for comparing phenotypes under the same classification, rather than as absolute turnover times.

### Quantifying consumed and produced DOC

We interpreted metabolic fluxes at the global scale by splitting the data into only-negative and only-positive values to represent consumption and production, respectively. Sums of the split raw fluxes of all analyzed metabolites constitute a quantitative description of each phenotype in its whole. We extracted global data monthly for the three depth layers analyzed before and converted metabolic fluxes into biogeochemical fluxes. Briefly, we calculated the annual global carbon flux of a specific depth layer in Gt C yr^-1^ as follows:

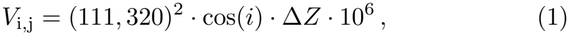

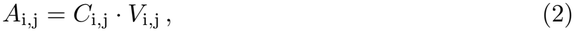

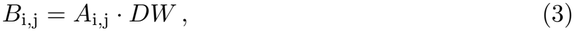

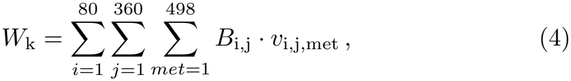

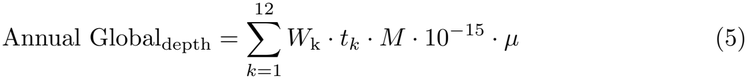

where *V_i,j_* is the volume of 1*^◦^*×1*^◦^* grid in m^3^, with 111,320 m the meridional length of latitude *i* and longitude *j*, Δ*Z* the thickness of the depth layer in m, here fixed to 5, and 10^6^ the conversion factor from m^3^ to mL; *C_i,j_* is MED4’s monthly cell concentration in cells mL per depth layer according to ref. [79], *A_i,j_* is the number of cells in grid (*i, j*), *DW* is MED4’s median single-cell dry mass in gDW cell*^−^*^1^, here 66×10*^−^*5 according to ref. [80], and *B_i,j_* is the biomass of grid (*i, j*) in g DW; *v_i,j,met,k_* is the metabolic flux of metabolite *met* in grid (*i, j*) in mmolC gDW*^−^*^1^ h*^−^*^1^, *W_k_* is the globally integrated carbon flux weighted upon biomass for month *k* in mmolC h*^−^*^1^, *t_k_* is the number of hours in month *k*, *M* is the molar mass of carbon in g C mmol*^−^*^1^, *µ* is the fraction of infected cells, here 0.3 following ref. [24], and 10*^−^*^15^ the conversion factor from g C to Gt C. For magnitudes in Gt C of labile, semi-labile and semi-refractory DOC, refer to Table S5. Richness and alpha diversity of DOC composition was computed using `specnumber` and `diversity` with the Shannon index, both from the vegan package v2.7-3. Radarcharts were generated with fmsb v0.7.6 [81] in R v4.4.1.

## Supplementary Information

Supplementary Information includes Figs. S1–S6, Tables S1–S5, and Appendices A1–A2. A PDF and an excel file are available with the online version of this paper.

## Data Availability

The six GSMs in SBML format, the resulting the 3,700+ leak-perturbed SBML files, and the scripts for model generation, niche computation, and downstream analyses are available at GitHub (https://github.com/cmandreani/Viral_Oceans) and archived at Zenodo (https://doi.org/10.5281/zenodo.25336495). The annual DOC flux magnitudes are provided in the Supplementary Information (Table S5).

## Acknowledgements

We thank Adam Martiny for providing excellent resources and expertise on cyanobacterial abundance, Craig Carlson for his guidance on the lability classification of metabolites, and Marie-Fanny Raccault for insightful discussions on the role of viruses in ocean biogeochemical models. We thank the following sponsors for their commitment: the European project BiOcean5d (award number 101059915), the project CALIPSO from the Virtual Earth System Research Institute (Schmidt Sciences), the ANR program APERO (ANR-21-CE01-0027), and TAXCY (ANR-23-CE02-0007). Computational support was provided by the Bioinformatics Core Facility of Nantes (BiRd-Biogenouest), Nantes Université, France. Views and opinions expressed are those of the author(s) alone and do not necessarily reflect those of the European Union or the European Research Executive Agency. Neither the European Union nor the granting authority can be held responsible for them.

## Author contributions statement

TBD.

## Supplementary Information

Table S1: Summary of reactions switched on/off due to metabolic reprogramming

Table S2: List of all reactions and optimal fluxes per model

Table S3: List of metabolites and chemical dictionary

Table S4: Chemical properties of metabolites (pubchem, rdkit)

Table S5: Annual biogeochemical fluxes (Gt C yr^-1^)

Appendix A1: Metabolic reprogramming by the virus P-HM2

Appendix A2: The realized metabolic niche

Figure S1: The fundamental metabolic niche

Figure S2: The realized metabolic niche

Figure S3: Viral-driven metabolic reorganization

Figure S4: Global projections

Figure S5: Seasonal variability

Figure S6: Quantitative changes of DOC

## Appendix A1 Metabolic reprogramming by the virus P-HM2

Our targeted modifications to central carbon metabolism differentially affect 68 chemical reactions, as 456 are proportionally affected to our custom blockages, i.e., from 20% to 80%, and 468 are inactive in all phenotypes when optimizing biomass (Tables S1 and S2).

We first noticed that all simulations of metabolic reprogramming converge on a sharp redox signature. The transhydrogenase reaction, which interconverts NADH and NADPH (R00112), increases between a ∼2-fold and a ∼10-fold. This shift is accompanied by a change in cofactor preference in amino acid biosynthesis: the virocell favors NADP-dependent homoserine (R01775), lysine (R04198) and histidine (R01773 and R04199) biosynthetic steps over their NAD-dependent alternatives. Notably, proton export is completely shut down (H_EX_, H_TRANS_), suggesting that the virus collapses proton motive force and might alter the host’s membrane potential. In parallel, the virocell upregulates both the thylakoid and periplasmic electron transport chains, together with their associated ATP synthases (R09503, R09542_Ferri_, R00086_th_; Warburg4, R03817_Ferrip_, R00086_p_), increasing photosynthetic ATP and NADPH production. Such a coordinated boost in redox rebalancing and reducing power would help sustain the energetic demands of viral replication, mirroring the host-wide redox rewiring reported for P-HM2 when infecting MED4 [35].

We further observed signs of carbon redirection driven by the viral *talC* (R08575) taking over the role of the host’s *talB* (R01827). The virocell’s response is powered by the activation of the FBP aldolase (R01068) and FBP phosphatase (R00762) reactions, which together generate the F6P and GAP pools that feed the viral route. Meanwhile, the deactivation of the alternative G6P-to-F6P isomerization (R03321) locks the carbon in the G6P pool and prevents it from re-entering glycolysis. This is a carbon overflow strategy: the virocell relieves the CP12 bottleneck by shunting carbon, that would otherwise accumulate as FBP and GAP, away from the Calvin-Benson cycle. While the model cannot establish causality, the flux distribution is consistent with experimental evidence saying that the phage-encoded transaldolase *talC* augments carbon flux through the non-oxidative pentose phosphate pathway [35].

Specifically, this overflow is mostly funneled through the folate cycle (R01655, R04325, R04326) to generate one-carbon units for the purine building blocks of viral DNA and, to a lesser extent, into isoprenoid precursors (R05884, R10177) likely for membrane synthesis. In parallel, the virocell heavily rewires nucleotide metabolism toward deoxynucleotide synthesis, activating the phosphorylation of dUDP, dADP, dTDP and dCDP to their corresponding dNTPs (R02331, R01137, R02093, R02371) and the de novo synthesis of AMP (R00189), while deactivating the competing routes that divert these intermediates toward ribonucleotides or alternative dNTP forms (R01548, R02091, R02018, R02326, R02327, R02096, R00257, R02372, R02024, R02325). This echoes the experimental observation that, in MED4 when infected by P-HM2, the carbon-redirection genes *talC* and *cp12* are co-expressed early in infection with *nrdA* and *nrdB*, which encode the ribonucleotide reductase that synthesizes dNTPs [35].

Together, these coordinated events evidence a profound viral takeover of host metabolism repurposed for viral DNA replication. Notably, this cascade emerges from only two targeted perturbations. Yet it recovers the redox rebalancing, carbon redirection and nucleotide funnelling that experimentalists have reported [35]. That a model built from such minimal perturbations reproduces the signatures measured by transcriptomics, enzymology, and physiological assays provides a mechanistic validation of the core logic of viral metabolic reprogramming resulting from this specific virus-host interaction.

## Appendix A2 The realized metabolic niche

We examined organismal growth across 40*^◦^*S to 40*^◦^*N at three depth layers combining seasonal data from June and December (Figure S2). At ∼5 m depth, the maximum realized biomass followed the order expected from the fundamental niche, decreasing from the uninfected host (MED4, 0.0574) to the virocell P-HM2 with 20% (P-HM2 20, 0.0539), 50% (P-HM2 50, 0.0500), 60% (P-HM2 60, 0.0400), 70% (P-HM2 70, 0.0300) and 80% (P-HM2 80, 0.0200) blockage. As infection severity increased, higher density peaks appeared at these maxima (Figure S2A), indicating that many locations allow growth up to a ceiling imposed by the carbon constraint; *i.e.*, infection is more limiting than the environment. With depth, this hierarchy gradually broke down. At ∼55 m depth, the uninfected host and the virocells P-HM2 20 to P-HM2 60 reached similar maxima around 59% of the uninfected maximum at surface (0.0341 to 0.0352, Figure S2B). At ∼105 m depth, the uninfected host and the virocells P-HM2 20 to P-HM2 70 reached similar maxima around 18% of the uninfected maximum at surface (0.0102 to 0.0108), with P-HM2 80 lower still at 14% (0.0082, Figure S2C). Together, these results suggest that the cost of viral metabolic reprogramming is fully expressed only where the environment is permissive, and is progressively masked where light and nutrient limitation take over. Accordingly, the overall flux distributions at the global scale largely overlapped among phenotypes and indicated that growth rate is not enough to resolve the full complexity of viral metabolic reprogramming, prompting us to look beyond this single metric.

**Table S1:** Summary of reactions switched on and off in MED4 when infected by P-HM2. For full list of reactions (n=992), including those up- and down- regulated by metabolic reprogramming (n=23), and unabbreviated metabolite names, refer to Table S2.

| **rxn_ID** | **rxn_formula** | **in_virocell** |
|---|---|---|
| R04326 | 5,10-MTHF[c] + PRPP[c] + H2O[c] ⟶ FGAR[c] + THF[c] | ON |
| R04325 | 10-CHO-THF[c] + PRPP[c] ⇌ FGAR[c] + THF[c] | ON |
| R01655 | 5,10-MTHF[c] + H2O[c] ⇌ 10-CHO-THF[c] + H[c] | ON |
| R00112 | NADPH[c] + NAD[c] ⇌ NADH[c] + NADP[c] | ON |
| R01068 | FBP[c] ⇌ GAP[c] + DHAP[c] | ON |
| R00762 | FBP[c] + H2O[c] ⟶ F6P[c] + Pi[c] | ON |
| R01775 | Hse[c] + NADP[c] ⇌ H[c] + Asp-4-semialdehyde[c] + NADPH[c] | ON |
| R05884 | HMBPP[c] + H[c] + NADPH[c] ⟶ H2O[c] + IPP[c] + NADP[c] | ON |
| R01217 | 5,10-MTHF[c] + 2.0 H[c] + 2.0 Fd_red[c] ⇌ 5-MTHF[c] + 2.0 Fd_ox[c] | ON |
| R04198 | THDP[c] + H2O[c] + NAD[c] ⇌ HTPA[c] + H[c] + NADH[c] | ON |
| R02740 | G6P[c] ⇌ beta-F6P[c] | ON |
| R01163 | H2O[c] + Histidinal[c] + NAD[c] ⇌ H[c] + His[c] + NADH[c] | ON |
| R03012 | Histidinol[c] + NAD[c] ⇌ H[c] + Histidinal[c] + NADH[c] | ON |
| R04930 | H2O[c] + SelenoCth[c] ⇌ 2-Oxobutanoate[c] + NH3[c] + SelenoCys[c] | ON |
| R10177 | 2.0 GGPP[c] ⇌ 15-cis-Phytoene[c] + 2.0 PPi[c] | ON |
| R00189 | ATP[c] + NH3[c] + Deamino[c] ⟶ AMP[c] + PPi[c] + NAD[c] | ON |
| R02371 | CMP[c] + dCDP[c] ⟶ Cytidine[c] + dCTP[c] | ON |
| R01137 | ATP[c] + dADP[c] ⟶ ADP[c] + dATP[c] | ON |
| R02093 | ATP[c] + dTDP[c] ⟶ ADP[c] + dTTP[c] | ON |
| R01880 | Uridine[c] + dGTP[c] ⇌ UMP[c] + dGDP[c] | ON |
| R01549 | Uridine[c] + dATP[c] ⟶ UMP[c] + dADP[c] | ON |
| HEX | H[e] ⇌ | OFF |
| HTRANS | H[c] ⇌ H[e] | OFF |
| R01827 | GAP[c] + S7P[c] ⇌ E4P[c] + F6P[c] | OFF |
| R08209 | HMBPP[c] + H[c] + NADH[c] ⟶ H2O[c] + IPP[c] + NAD[c] | OFF |
| R01224 | 5,10-MTHF[c] + H[c] + NADPH[c] ⟶ 5-MTHF[c] + NADP[c] | OFF |
| R01158 | H2O[c] + Histidinol[c] + 2.0 NAD[c] ⟶ 2.0 H[c] + His[c] + 2.0 NADH[c] | OFF |
| R02508 | Cth[c] + SUCC[c] ⟶ Cys[c] + O-SuccinyHse[c] | OFF |
| R04946 | SelenoCys[c] + O-SuccinyHse[c] ⇌ SelenoCth[c] + SUCC[c] | OFF |
| R02065 | 2.0 GGPP[c] ⟶ PPi[c] + Prephytoene-PP[c] | OFF |
| R04218 | Prephytoene-PP[c] ⟶ 15-cis-Phytoene[c] + PPi[c] | OFF |
| R02326 | ATP[c] + dCDP[c] ⟶ ADP[c] + dCTP[c] | OFF |
| R00257 | ATP[c] + Deamino[c] + H2O[c] + Gln[c] ⟶ AMP[c] + PPi[c] + Glu[c] + NAD[c] | OFF |
| R02018 | H2O[c] + Trx-SS[c] + dUDP[c] ⇌ Trx-SH[c] + UDP[c] | OFF |
| R02096 | CMP[c] + dTDP[c] ⇌ Cytidine[c] + dTTP[c] | OFF |
| R02327 | UMP[c] + dCDP[c] ⟶ Uridine[c] + dCTP[c] | OFF |
| R11579 | 6.0 H[c] + Heme[c] + 3.0 O2[c] + 6.0 Fd_red[c] ⇌ Biliverdin[c] + CO[c] + Fe2+[c] + 3.0 H2O[c] + 6.0 Fd_ox[c] | OFF |
| R02091 | Cytidine[c] + dGTP[c] ⇌ CMP[c] + dGDP[c] | OFF |
| R01548 | Cytidine[c] + dATP[c] ⇌ CMP[c] + dADP[c] | OFF |
| R03321 | G6P[c] ⇌ F6P[c] | OFF |
| R04199 | THDP[c] + H2O[c] + NADP[c] ⇌ HTPA[c] + H[c] + NADPH[c] | OFF |
| R01773 | Hse[c] + NAD[c] ⇌ H[c] + Asp-4-semialdehyde[c] + NADH[c] | OFF |

## Notes

https://github.com/cmandreani/Viral_Oceans

### Competing Interest Statement

The authors have declared no competing interest.

